# Structures of podovirus DNA-injection proteins provide insights into the assembly mechanism of the molecular apparatus responsible for translocation of viral DNA into host cells

**DOI:** 10.64898/2026.12.21.775670

**Authors:** Lingfei Liang, Haiyan Zhao, Liang Tang

## Abstract

Short-tailed double-stranded DNA (dsDNA) bacteriophages, also known as podoviruses, often encode a set of phage proteins essential for delivery of phage DNA to host cells to enable infection. These DNA-injection proteins are thought to do so by assembling into a DNA-injection apparatus that creates a molecular channel across the host cell envelope upon phage attachment, a mechanism that is distinct from those of eukaryotic viruses. Here we report the isolation of the native DNA-injection apparatus from *Shigella* podovirus Sf6, showing a linear extended structure of ∼550 Å, and *in vitro* formation of sub-assemblies with the N-terminal domains of DNA-injection protein gp12 and gp20 from Sf6 and its relative phage P22 respectively. We further determined 2.8Å-resolution X-ray structures of both sub-assemblies, representing the first high-resolution structures of tailed phage DNA-injection proteins in functional states. The structures reveal a consistent architecture of an undecameric mushroom-like assembly with a central channel that is poised for passage of dsDNA. The two proteins share a conserved, unique fold consisting of eight α-helices connected by short loops containing conserved Gly and Pro residues. Helix α8 plays a central role in assembly of protein monomers into the ring-like oligomer. These conserved structural features and the overall dimensions of the domains suggest that the DNA-injection proteins must be at least partially unfolded in order to travel from inside of phage particles through the narrow phage tail conduit toward the host cell envelope, where they assemble into a molecular channel for phage DNA passage. These results suggest a common, assemble-on-site mechanism of the DNA-injection apparatus upon host attachment in these podoviruses.

**Significance Statement:** During the early stage of infection following host attachment, podovirus DNA-injection proteins must transport from inside of the phage particle through the channel in the phage tail towards the host cell envelope to presumably form a membrane-spanning conduit to enable phage DNA to move across the host cell envelope into the cytoplasm. The sizes of the podovirus DNA-injection proteins indicate that this process requires partial unfolding of those proteins so that they can travel through the narrow channel of the phage tail. However, little is known about the molecular mechanisms of this process. Here we report the in vitro assembly into oligomeric, tube-like structures of two orthologous DNA-injection proteins gp12 and gp20 from phage Sf6 and P22 respectively using their truncated versions. We further determined their X-ray structures, the first of such proteins in their functional form to the best of our knowledge, which reveals how a conserved novel helical protein fold forms a molecular channel for dsDNA translocation. We suggest that the similar orientation of the three long α-helices enables protein unfolding and refolding in a relatively narrow space and that the conserved Gly and Pro residues at helical connections provide structural flexibility for such conversion. This finding opens avenues to new measures to combat antibiotic-resistant bacterial pathogens by exploiting the capability of phage DNA-injection proteins to form a channel across bacterial cell envelopes.

## INTRODUCTION

Genetic material internalization is a key step for viral infection and propagation. Tailed double-stranded DNA (dsDNA) bacteriophages use a sophisticated tail complex to inject the dsDNA to host cytoplasm, leaving the empty capsid outside the cell wall. While myoviruses use a long contractile tail (1) and siphoviruses co-opt host membrane proteins (2) to overcome the barrier of cell envelopes, podoviruses have evolved a unique, elegant mechanism, which involves assembly of a molecular apparatus by phage-encoded DNA-injection proteins (also known as pilot proteins, internal proteins or E-proteins) as an extension of the short phage tail to cross the host cell envelope.

Early studies showed that after the podovirus P22 adsorbed to *Salmonella* cells, three E-proteins gp7, gp20, and gp16 were released form the virion (3). Phages with null mutants in any of these genes assemble morphologically normal virions that do not deliver their DNA properly (4–6). Furthermore, gp16 was found to partition into the extracted host cytoplasmic membrane and is able to mediate the active transport of P22 DNA across the membrane (7). The three pilot proteins (gp14, gp15, and gp16) of phage T7 are injected into host cells prior to DNA (8). Similarly, P22 ejects the three pilot proteins ahead of DNA ejection (9). T7 gp16 contains an N-terminal lytic transglycosylase motif, which is absent in P22 pilot proteins, and was shown to be essential for degrading the peptidoglycan under suboptimal conditions of growth (10, 11). The gp16 C-terminal charged residues are required for viral genome entry and gp16 cooperates with gp15 in translocating DNA into cells (12). Gp15 and gp16 form a spiral ring complex, binding both DNA and liposomes (13). Analysis on isolated outer and inner membranes of T7-infected cell suggested that gp14 associates with the outer membrane, whereas gp15 and gp16 form a complex associated with both the outer and inner membranes (12). CryoET studies of P22 and T7 showed that an extended tube-like structure was formed spanning the bacterial cell envelope upon phage adsorption (14, 15), potentially formed by pilot proteins. Similar elongated density spanning the host cell envelope was also observed in podovirus ε15 (16). However, those tail extensions were observed at low resolution, which prevented unambiguous identification of the proteins contributing to the observed density. These studies suggest that the pilot proteins are initially packed inside mature phage particles and, upon adsorption to host bacteria, translocate to the host bacterial envelope, where they assemble into a molecular apparatus that allows phage DNA to move across host cell envelope into the host cytoplasm.

Podovirus pilot proteins display various conformational forms when inside the capsid. T7, K1E and P-SPP7 all have an easily distinguishable internal core consisting of stacked rings of the three DNA-injection proteins with well-defined structures (11, 17–20). High resolution studies of the T7 shows a well-structured core comprised of a 4-fold gp16 ring, an 8-fold gp15 ring, and a putative 8-fold gp14 ring (11). In the majority of podoviruses such as Sf6, P22 and T4, pilot proteins show less well defined or likely un-structured conformations (21–25). Bubblegram Imaging showed that the three pilot proteins of phage P22 were loosely clustered around the proximal end of the portal barrel, likely binding to the portal protein (26).

The tail channel is known as the only means of exit of the pilot proteins and DNA. T7 and P22 have an average inner diameter of ∼40Å throughout the tail tube with a constriction of 33Å at the portal protein (11, 20, 27–29). With such a constriction, it is hardly possible for pilot proteins to pass through the tail tube in the form of a compact, globular conformation given their molecular weights. Therefore, the pilot proteins are thought to have to transition to an at least partially unfolded state so that they can pass through the narrow tail tube. It was speculated in case of T7 that these pilot proteins could unfold like opening a carpenter’s ruler, where each segment of the ruler corresponds to an α-helix, to form a linear string of α-helices (30). For other podoviruses such as Sf6 and P22, the pilot proteins are likely already partially unfolded when inside mature phage particles, and may or may not undergo further unfolding. Upon arriving at the host cell envelope, pilot proteins must refold quickly in order to assemble the DNA-injection apparatus. Indeed, Sf6 pilot protein gp12 expressed and purified in vitro adopts largely unfolded conformations and can refold and assemble into a tube-like structure (31). T7 pilot proteins gp15 and gp16 have been observed to have relatively low thermal transition Tm and they can refold from partial unfolded states (13).

To date, there is no high-resolution structure of any of these pilot proteins in functional states poised for phage DNA translocation. Little is known about how those DNA-injection proteins translocate and assemble into the extended molecular apparatus spanning the host cell envelope. We previously reported the low resolution EM reconstruction of Sf6 gp12 decamer, revealing a two-domain architecture composed of a crown domain and a stem domain with a constricted central channel (31). Here we report the isolation of the native DNA-injection apparatus from *Shigella* podovirus Sf6 and *in vitro* preparation of sub-assemblies with the N-terminal domains of DNA-injection protein gp12 and gp20 from Sf6 and P22 respectively. We further determined 2.8Å-resolution X-ray structures of both sub-assemblies, representing the first high-resolution structures of podovirus DNA-injection proteins in functional states. These results provide insights into the assembly mechanism of the DNA-injection apparatus that enables phage DNA to surpass the barrier of the host cell envelope, and underlying structural basis for DNA-injection protein unfolding and refolding during the assembly of such molecular apparatus.

## RESULTS AND DISCUSSION

### Sf6 assembles an extended tail for DNA injection

To examine if and how Sf6 forms a tail extension at the early stage of infection, we designed *in vivo* experiment to induce the assembly of the DNA-injection apparatus by allowing Sf6 to infect *Shigella flexneri* M94 cells. Sf6 genome entry normally occurs in a few minutes. We varied the incubation period from 5 to 25 minutes and found that 15min-incubation resulted in most particles with extended tails examined by negative staining EM (nsEM). The resulting Sf6 phage particles were found at distinct stages of the DNA injection process: (i) an intact phage before DNA injection, (ii) a partially empty particle with extended tail, and (iii) a ghost with long tail or (iv) short tail (the extended tail was likely disassembled) (**Fig. 1A**). Extended tails were evident in the electron micrographs that are distinct from the original phage tail. Representative particles with outstanding extended tails are shown in **Fig. 1B**. These extended tail structures have an overall length of ∼550Å with an inner diameter of ∼32Å. The length of native Sf6 tail is about 200Å from the vertex of the capsid to the end of tail spikes (32). The central tail tube formed by the portal and two tail proteins gp7 and gp8 is shorter, about 120Å beyond the capsid vertex. The net increased length of such extended tail structure is therefore ∼430 Å, in line with those observed in T7 (450 Å), and the inner diameter is close to the constriction of the portal ring (33Å) (28). Such an inner diameter makes these extended tail structures readily accommodate dsDNA.

**Fig. 1.**
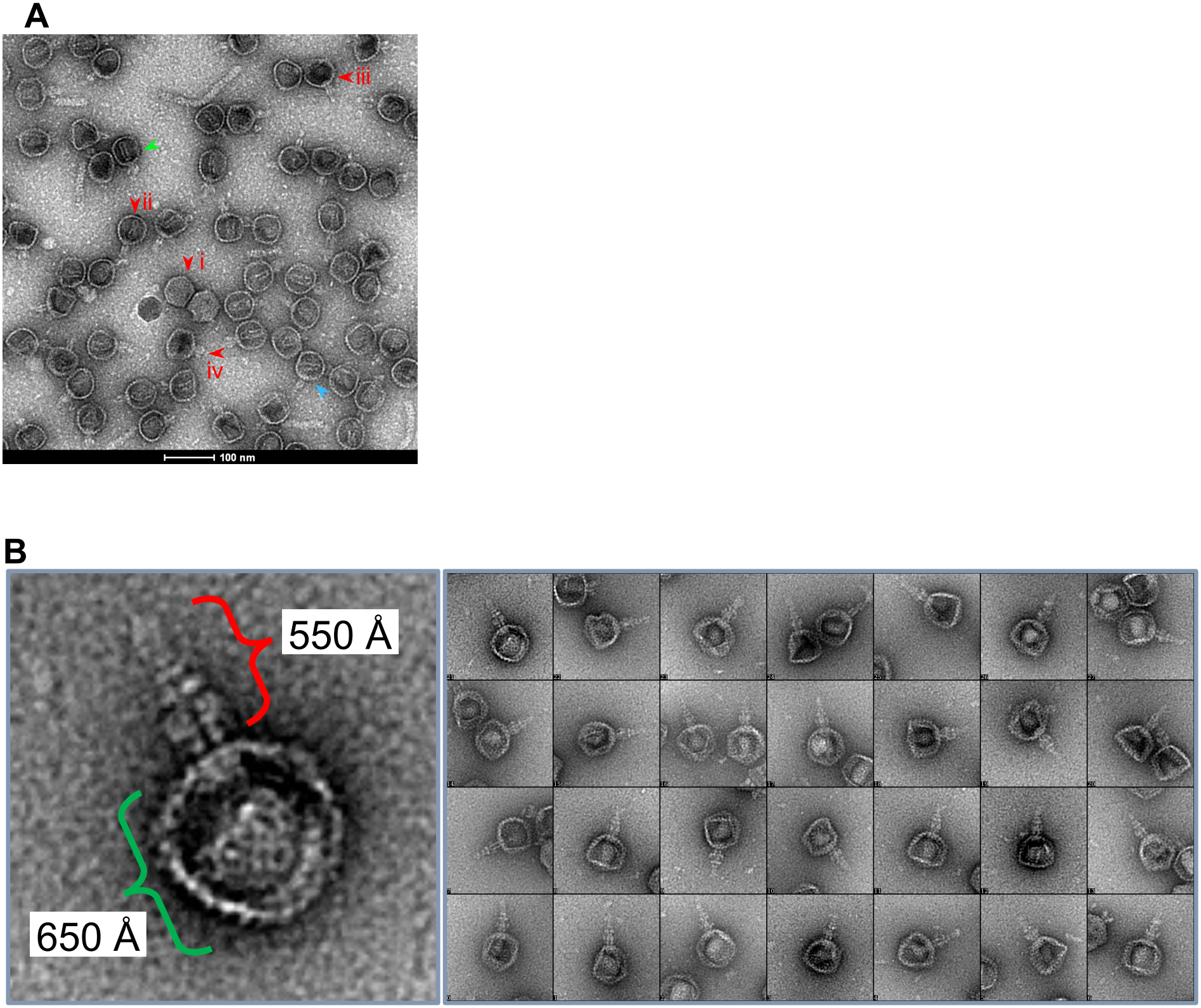
Negative staining electron microscopic (nsEM) analysis of Sf6 DNA-injection apparatus. (A) A negative staining electron micrograph showing: (i) an intact phage before DNA injection; (ii) a partially empty particle with extended tail; (iii) a ghost with long tail; (iv) a ghost with short tail. Most *in situ* tubes are parallel to the tail (green arrow); few are at an angle (cyan arrow). (B) Representatives of purified post-infection Sf6 particles showing extended tails. The left panel is a close-up view showing the extended tail of ∼550Å and the capsid of ∼650 Å for comparison.

### Sf6 gp12NTD and P22 gp20NTD both spontaneously assemble into a ring-like complex

The Sf6 gp12 protein contains 431 amino acid residues, making up two structural domains (31). There are two predicted transmembrane helices at the N terminus spanning residues 1-18 and 46-64. We designed three N-terminal constructs, excluding the transmembrane helices, terminating prior to, at the end of, and after a predicted conserved long α-helix (residues 184-211), namely constructs gp12(65-183), gp12(65-211), and gp12(65-221) respectively. The gp12(65-211) (referred to as gp12NTD) (**Fig. S1A** left) and gp12(65-221) both form an oligomer in solution while the short construct, gp12(65-183), exists as a monomer regardless of concentration, suggesting that residues 184-211 are required for protein homo-oligomerization. The gp12NTD sample was examined with nsEM and cryoEM. A remarkable ring-like structure with a central hole was observed (**Fig. S1A**, the two central panels). 2D classification of cryoEM images clearly shows the C11 symmetry (**Fig. S1A**, right panel). The gp12 orthologue P22 gp20 was analyzed likewise. Similarly, gp20NTD (residues 67-214) and gp20(67-224) (corresponding in sequence to gp12NTDand gp12(65-221) respectively) both form an oligomer in solution (**Fig. S1B** left) while gp20(67-186) exists as a monomer. Gp20NTD forms a similar ring-like structure shown by nsEM (**Fig. S1B** right). 2D classification by EMAN2 (33) and RELION (34) resulted in class averages predominantly representing the view down the ring axis of the particles. Closer inspection revealed that this ring-like structure has two stacked concentric rings (**Fig. S1C** left), resembling that observed for Sf6 gp12NTD. Roughly, the inner diameter of the whole ring is 36Å, and the outer diameter of the small and big ring is 75Å and 106Å respectively, consistent with those of the crown and stem domains as observed in the nsEM reconstruction (ref). By comparing the diameters of this P22 gp20NTD class-average with those of the EM density of the full-length gp12 (**Fig. S1C** right) (31), we found that the P22 gp20NTD resembles the structure of the gp12 crown domain. Considering the high sequence identity (42.9%) between gp12NTD and gp20NTD (**Fig. 5C**), it is likely that the gp12NTD corresponds to the crown domain and thus the CTD corresponds to the stem domain.

### The X-ray structures of gp12NTD and gp20NTD complexes reveal a conserved architecture with a central channel poised for dsDNA translocation

We determined X-ray structures at 2.8Å resolution of both gp12NTD and gp20NTD complexes. X-ray diffraction data to 2.8Å resolution were obtained for both proteins. Experimental phasing with seleno-methionine and heavy atom derivatives were not successful for gp12NTD. The gp20NTD structure was first solved by seleno-methionine SAD phasing, and was then used as the initial model to solve gp12NTD structure by molecular replacement (**Table 1**).

**Table 1.**
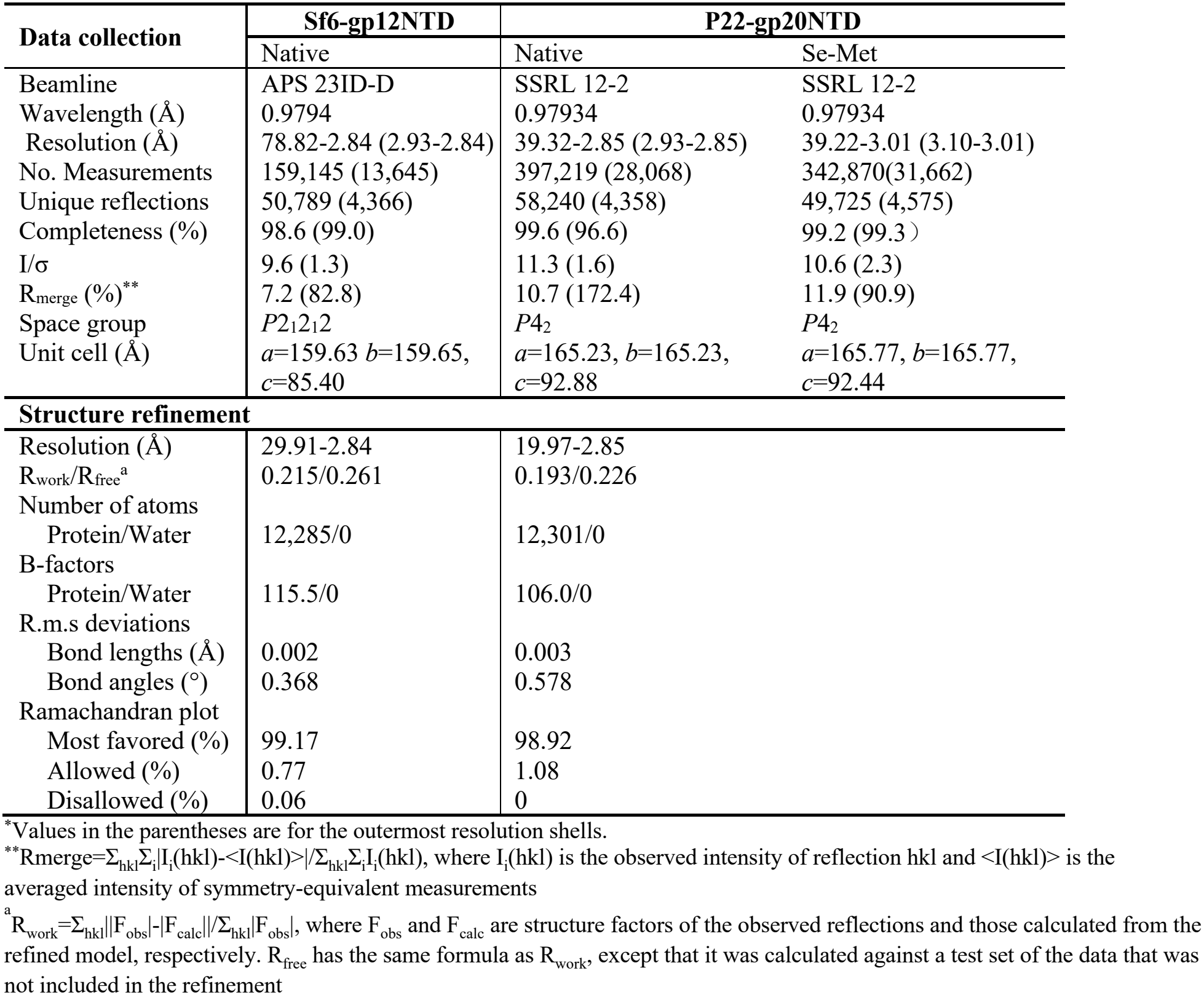
X-ray data collection and structure refinement statistics.

| **Data collection** | **Sf6-gp12NTD** | **P22-gp20NTD** |  |
|  | Native | Native | Se-Met |
|---|---|---|---|
| Beamline | APS 23ID-D | SSRL 12-2 | SSRL 12-2 |
| Wavelength (Å) | 0.9794 | 0.97934 | 0.97934 |
| Resolution (Å) | 78.82-2.84 (2.93-2.84) | 39.32-2.85 (2.93-2.85) | 39.22-3.01 (3.10-3.01) |
| No. Measurements | 159,145 (13,645) | 397,219 (28,068) | 342,870(31,662) |
| Unique reflections | 50,789 (4,366) | 58,240 (4,358) | 49,725 (4,575) |
| Completeness (%) | 98.6 (99.0) | 99.6 (96.6) | 99.2 (99.3） |
| I/σ | 9.6 (1.3) | 11.3 (1.6) | 10.6 (2.3) |
| R<sub>merge</sub> (%)<sup>**</sup> | 7.2 (82.8) | 10.7 (172.4) | 11.9 (90.9) |
| Space group | *P*2<sub>1</sub>2<sub>1</sub>2 | *P*4<sub>2</sub> | *P*4<sub>2</sub> |
| Unit cell (Å) | *a*=159.63 *b*=159.65, *c*=85.40 | *a*=165.23, *b*=165.23, *c*=92.88 | *a*=165.77, *b*=165.77, *c*=92.44 |
| **Structure refinement** |  |  |  |
| Resolution (Å) | 29.91-2.84 | 19.97-2.85 |  |
| R<sub>work</sub>/R<sub>free</sub><sup>a</sup> | 0.215/0.261 | 0.193/0.226 |  |
| Number of atoms |  |  |  |
| Protein/Water | 12,285/0 | 12,301/0 |  |
| B-factors |  |  |  |
| Protein/Water | 115.5/0 | 106.0/0 |  |
| R.m.s deviations |  |  |  |
| Bond lengths (Å) | 0.002 | 0.003 |  |
| Bond angles (°) | 0.368 | 0.578 |  |
| Ramachandran plot |  |  |  |
| Most favored (%) | 99.17 | 98.92 |  |
| Allowed (%) | 0.77 | 1.08 |  |
| Disallowed (%) | 0.06 | 0 |  |

<sup>\*</sup>Values in the parentheses are for the outermost resolution shells.
<sup>\*\*</sup>Rmerge=Σ<sub>hkl</sub>Σ<sub>i</sub>|I<sub>i</sub>(hkl)-<I(hkl)>|/Σ<sub>hkl</sub>Σ<sub>i</sub>I<sub>i</sub>(hkl), where I<sub>i</sub>(hkl) is the observed intensity of reflection hkl and <I(hkl)> is the averaged intensity of symmetry-equivalent measurements
<sup>a</sup>R<sub>work</sub>=Σ<sub>hkl</sub>||F<sub>obs</sub>|-|F<sub>calc</sub>||/Σ<sub>hkl</sub>|F<sub>obs</sub>|, where F<sub>obs</sub> and F<sub>calc</sub> are structure factors of the observed reflections and those calculated from the refined model, respectively. R<sub>free</sub> has the same formula as R<sub>work</sub>, except that it was calculated against a test set of the data that was not included in the refinement

The gp12NTD was crystallized in the space group P2_1_2_1_2, with eleven molecules in the crystallographic asymmetric unit arranged circularly to form a channel (**Fig. 2A**). The undecameric assembly has ∼100Å external diameter and ∼91Å height (**Fig. 2B**). The central channel constricting from about 42Å at the crown to about 23Å at the stem can accommodate B-form dsDNA, presumably for DNA translocation (**Fig. S2**). The outer surface of the ring has remarkable negative electrostatic potential except at the opening of the crown, while the overall negatively charged surface of the interior is segmented by several positive residues, including K108, K193, and R203 (**Fig. 2B**). Such electrostatic potential distribution is similar with the interior of H-protein, a DNA-conducting tube of tail-less coliphage ΦX174(35). Gp12NTD monomer consists of eight α-helices, forming a three-helix bundle and a four-helix bundle sharing the long helix α3 (**Fig. 2C**). The three long helices α1, α3, α8 and one short helix α6 share the same amino to carboxyl end orientation while all the other short helices have an opposite orientation (**Fig. 3A**). Likely due to molecular packing in crystals, the electron density map corresponding to the solvent-exposed loops α3α4 and α6α7 was weak, so this piece of model is not as accurate.

**Fig. 2.**
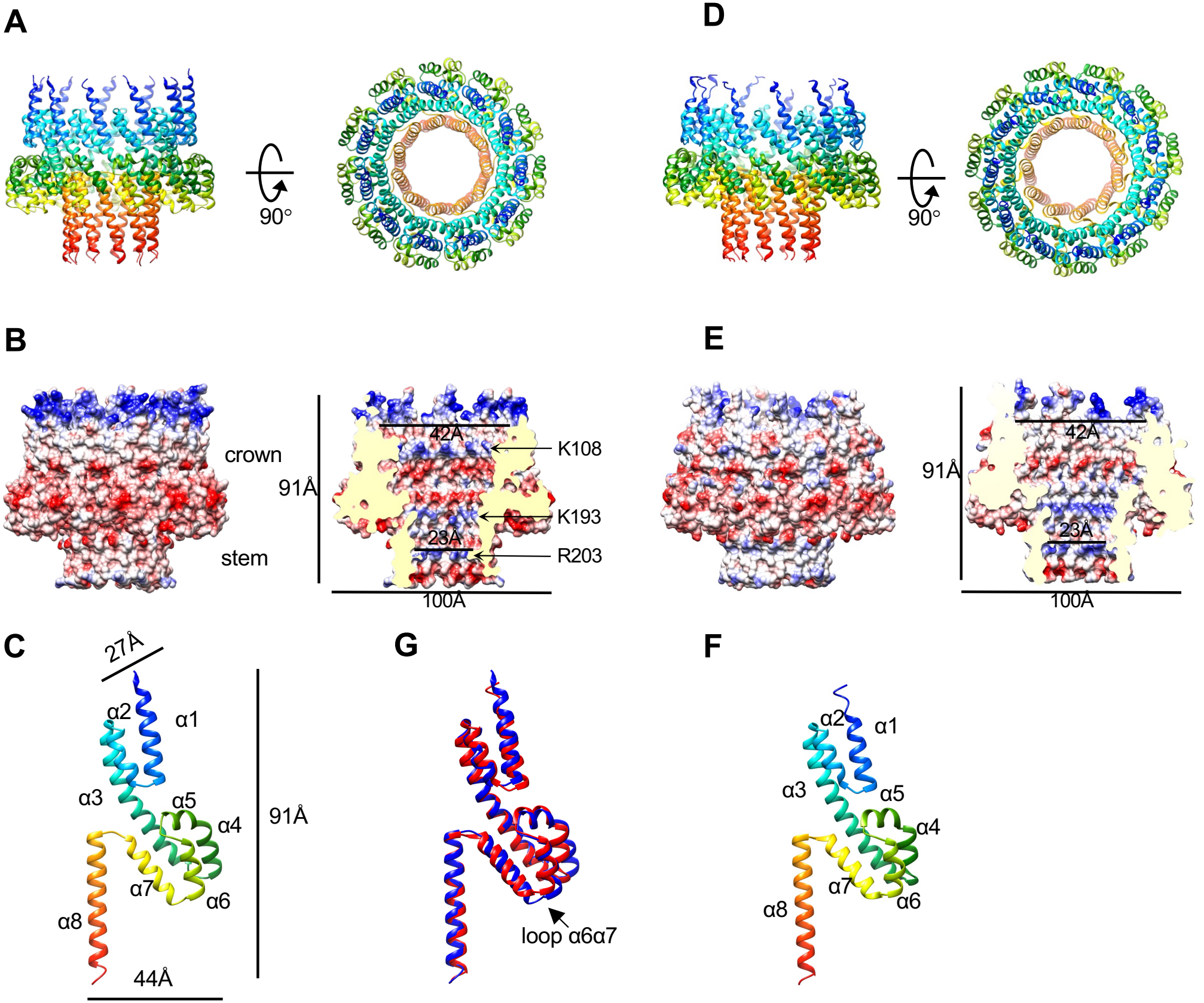
The X-ray structures of gp12NTD (A-C) and gp20NTD (D-F). (A, D) Ribbon diagram of gp12/gp20NTD undecamer with residues colored in rainbow from N-terminus in blue to C-terminus in red. (B, E) Molecular surface of undecameric gp12/gp20NTD colored according to electrostatic potential. Blue and red colours correspond to positive and negative potential of 10 kcal/(mol*e), respectively. (C, F) Gp12/gp20NTD monomer is shown in an orientation that the left is inside of tube and the right is outside of tube. Both molecules are composed of eight α-helices, colored with the same color scheme of the undecamer. (G) Superimposition of gp12NTD (blue) and gp20NTD (red). The variation at the loop α6α7 is indicated with a black arrow.

**Fig. 3.**
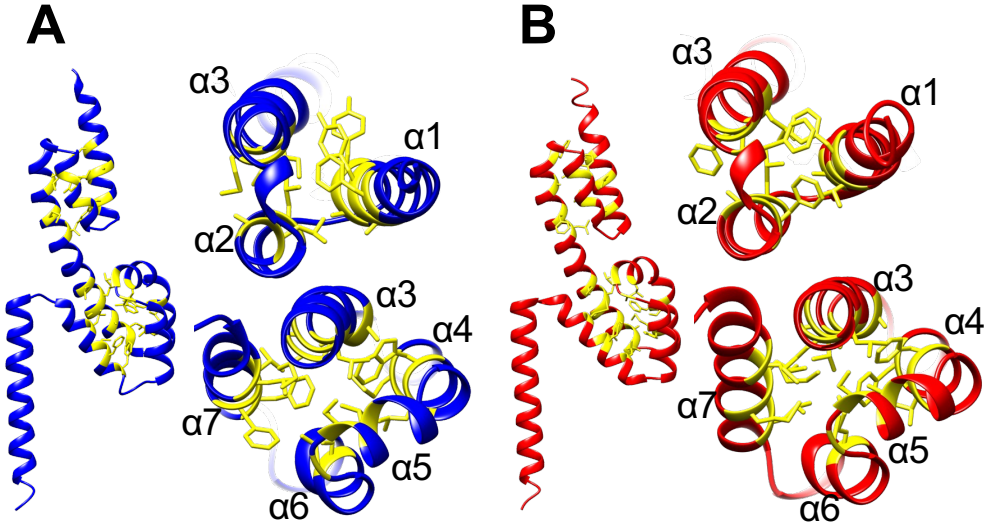
Hydrophobic cores in gp12NTD (A) and gp20NTD (B). Hydrophobic residues contributing to the hydrophobic core are shown as atoms in yellow. Top views of the three-helix bundle and the four-helix bundle are shown on the right of the whole molecule.

Given the clear sequence identity, it is not surprising that gp20NTD has conserved protein fold with gp12NTD (**Fig. 2D-F**). Superimposition of the two molecules results in a RMSD of 1.853Å between 144 CA atom pairs. The largest deviation was observed at the loop α6α7, which, in gp20NTD, tilts slightly away from the helices α3 and α4 (**Fig. 2G**). However, based on the fact that the gp12NTD loop α6α7 structure was less well defined in the crystal and the observation that loop α6α7 was not involved in molecular interactions, we assume that such deviation does not suggest a significant structural difference between gp12 and gp20. Gp20NTD undecamer has same dimensions with those of gp12NTD, whereas the electrostatic potential in the interior is less prominent, with similar distribution at the stem but fewer negative charges at the crown (**Fig. 2E**).

### The helical protein fold and intra-molecular interactions

The gp12NTD structure is composed of eight α-helices that can be divided into three parts (**Fig. 2C**). The α1, α2, and the first half of α3 constitute an antiparallel three-helix bundle; the second half of α3, the α4, α6 and α7 constitute an antiparallel four-helix bundle; while the α8 extends away from the bundles. The very short α5 is perpendicular to the four-helix bundle, making up the hydrophobic core (as shown below).

A DALI search to identify structural homologues of gp12NTD yielded several hits from the protein database (PDB) with a variety of functions. The best match was the α-catenin-like protein HMP-1 (PDB code 5XA5 (36)) with a DALI Z-score of 5.4. Similar to gp12NTD, HMP-1 has one long helix connecting two helix bundles. 3D superimposition reveals similar spatial arrangement of gp12NTD α2, α3, α4, α6, and α7 in HMP-1 structure, but with altered helix lengths and orientations (**Fig. S3**). The position of gp12NTD α1 is occupied by the HMP-2 helix, which forms a five-helix bundle with HMP-1 in the complex (**Fig. S3B**). Several other top hits were related to flagellar biosynthesis: the flagellar export cochaperone from H. *pylori* (PDB code 3K1I), the flagellin from B. *subtilis* (PDB code 5WJT), and the flagellar hook-associated protein from L. *pneumophila* (PDB code 5YTI), which had Z-scores of 5.3, 5.1, and 5.0 respectively. Nevertheless, such structural similarities by DALI are essentially local as they reside in either the three- or the four-helix bundle of gp12NTD, but not both. Moreover, gp12 exhibits no noticeable sequence similarities with these hits. Therefore, the structural similarities detected with DALI are unlikely to have functional relevance. This indicates that the gp12NTD and gp12NTD structures represent a new fold.

In both gp12NTD and gp20NTD structures, the two helix bundles are stabilized by tightly packed hydrophobic cores (**Fig. 3**). In gp12NTD, the three-helix bundle forms a hydrophobic core mainly by F76, L92, L95, V106, M110, and I113 (**Fig. 3A**). Residues on these positions in gp20NTD are all hydrophobic (**Fig. 3B&5C**). The other core involves seventeen hydrophobic residues on exactly the same positions in gp12NTD and gp20NTD **(Fig. 3&5C)**, suggesting that these residues are important for the protein fold. On the contrary, few polar interactions are found contributing to the tertiary structure. Three and four pairs of residues form inter-helical hydrogen bonds in gp12NTD and gp20NTD respectively (**Fig. S4**). Among these, only one pair is conserved in the two structures, which is between Ala on α1 and Arg on α5. This suggests that the hydrophobic interaction rather than the hydrogen bond holds the protein fold. Consistently, stability investigation of gp12 counterpart gp15 in podovirus T7 with the chaotrope guanidine hydrochloride (GuHCl) has indicated that hydrophobic interactions mainly contribute to the stability of gp15 (37).

### A network of intermolecular interactions stabilizes the ring-like complexes

The monomeric interface of the undercameric gp12NTD was analyzed using the Protein Interfaces, Surfaces and Assemblies (PISA) server (38), and the results suggested a stable complex. Each monomer is involved in extensive interactions with its two neighboring molecules, resulting in the burial of 35% (3,700Å^2^) of the total solvent-accessible surface. The contacts between two monomers are made by 7 hydrogen bonds, 11 salt bridges, and hydrophobic interactions (**Table S1**). A cluster of charged residues at the crown part forms complex polar interactions, contributing to the stability of the assembly (**Fig. 4A).** This is reflected on the electrostatic potential where the positive charged convex is embedded in the negative charged concave of the neighboring molecule (**Fig. 4B**). Correspondingly, in the gp20NTD structure, two salt bridges are formed between the adjacent helices α3, although without distinctive positive and negative potential (**Fig, 4C&D**). Another four hydrogen bonds are found at the connection of the two domains between helices α3 and α7 of one molecule and helices α7 and α8 of another (**Fig. 4A&C**). Interestingly, between the two neighboring helices α8, a conserved Asp:Arg salt bridge is found while gp12NTD has an additional hydrogen bond and gp20NTD has a salt bridge (**Fig. 4A&C**). Such interactions are important for formation of the oligomer because, as the protein purification process showed that gp12(65-183) exists as a monomer in solution while gp12NTD forms an oligomer. This is also true for gp20NTD. It is likely that the salt bridges and/or hydrogen bonds at the stem may serve to orient the two helices α8 in a parallel pattern at the early step of assembly so that homo-oligomerization could occur correctly.

**Fig. 4.**
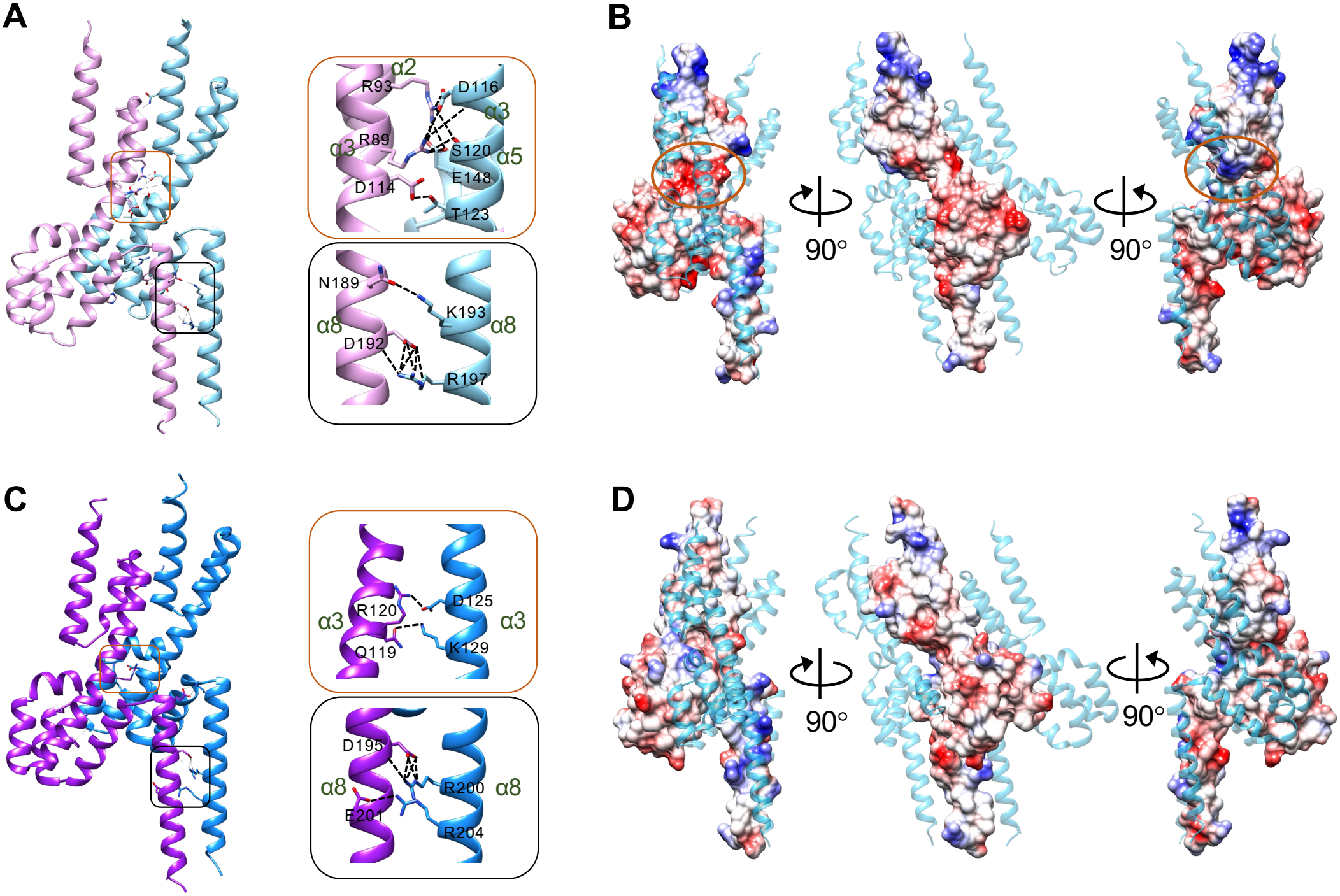
Hydrophilic intermolecular interactions in gp12NTD (A, B) and gp20NTD (C, D) structures. (A, C)Two neighboring monomers are colored purple and blue. Three clusters of intermolecular hydrogen bonds and salt bridges are found, with the crown and stem ones highlighted in the rounded rectangles on the right. Residues and helices are labeled. (B, D)Three neighboring monomers are shown with the middle one represented as molecular surface colored according to electric potential and the two on side as transparent ribbons colored in cyan. In (C), the crown charge cluster is highlighted with the green oval. The electric potential is calculated with UCSF Chimera; blue and red color represents an electrostatic potential of +10 and −10 kcal/(mol*e) respectively.

The ring-like assembly also involves hydrophobic intermolecular interactions. The most noticeable one is at the center of the molecule where L130 inserts into the hydrophobic pocket of the other chain formed by helices α3, α5, and α7. Another one is at the turning of helices α7 and α8 where M179, L182, L190, and M194 of one chain are packed closely with I185 and F188 of the other chain (**Fig. S5A**). Both patterns are conserved in the gp20NTD structure (**Fig. S5B**).

### Structural features that enable DNA-injection proteins to pass through the narrow tail tube

The DNA-injection proteins was not visible in previous cryo-EM structures of P22 (21, 32). Nevertheless, they are not dispersed within the capsid like those in phage T4 (39). Bubblegram Imaging suggests that the three proteins were loosely clustered around the proximal end of the portal barrel (26). Therefore, the DNA-injection proteins are likely less well ordered or partially unfolded (21). The portal-tail adaptor channel has an inner constriction of 33Å (28) and is partially occupied by the leading end of the dsDNA (21). The structures reported here show that the gp12NTD/gp20NTD monomer has a width of 44Å (**Fig. 2C**). Therefore, the protein molecule could not pass through the channel at a folded state. While all of the DNA remained inside the capsid with osmotic pressure, the DNA-injection proteins can still be ejected (9). This suggests that the diameter of the protein structure going through the channel should be ∼13Å at most, about the diameter of an α-helix. The DNA-injection proteins must at least partially unfold so that they can go through the narrow tail channel. However, little is known how this occurs. Here, the atomic structures of gp12NTD/gp20NTD offer insights into the structural basis, where the proteins adopt conformations that may allow them to readily transform into a linear string of α-helices to enable translocation through the narrow phage tail channel.

The structure is intriguing that, among the eight α-helices, the three long ones α1, α3, and α8 all have a consistent N to C orientation (**Fig. 5A**). We think such arrangement should play a role in protein partial unfolding. Imagining that one end of the molecule is fixed and the other end is stretched out (treating each helix as a rigid body) until the molecule becomes a linear string of α-helices, only the shorter α-helices including α2, α4, α5, α7 are flipped over (**Fig. 5A**). This suggests that the protein topology is such that the partial unfolding of gp12/gp20 is strategically space-saving as it travels through the portal channel.

**Fig. 5.**
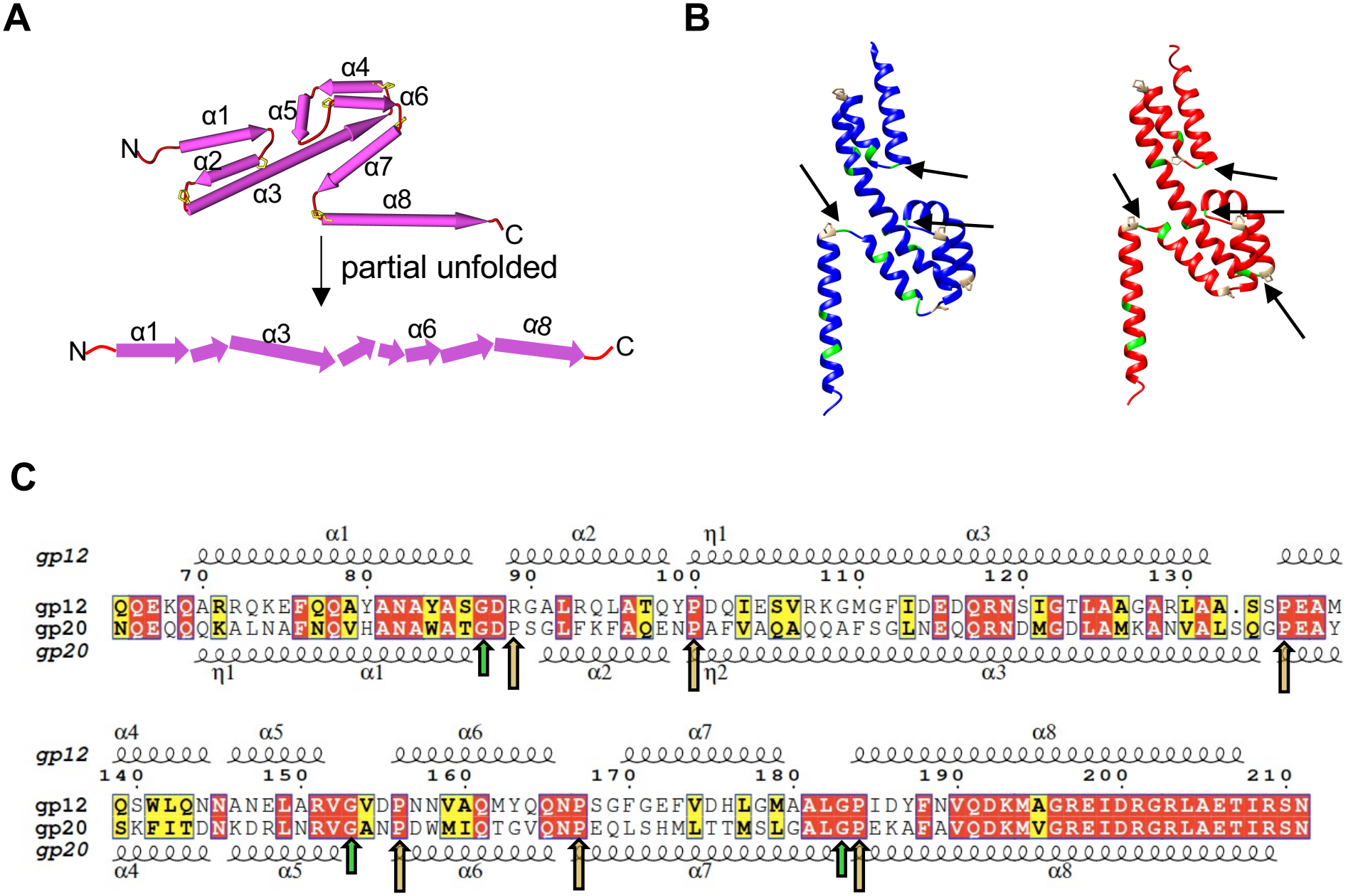
Structural basis for protein partial unfolding. (A) Gp12NTD (90° rotated to left compared with Fig. 2C) is shown as pipes with the direction from the amino end to the carboxyl end. Notice that the helices α1, α3, α6, and α8 do not change direction on partial unfolding. (B) Pro and Gly residues in gp12NTD (left) and gp20NTD (right) are colored in tan and green respectively. Gly at turns are emphasized with arrows. (C) Sequence alignment of Sf6-gp12NTD and P22-gp20NTD. Secondary structures of gp12NTD and gp20NTD are shown on the top and bottom of the sequence alignment. Identical residues are in red while similar residues are in yellow. Pro and conserved Gly residues in turns are indicated with tan and green arrows respectively.

Furthermore, for proteins to change from a folded to a linear conformation, the residues between two successive helices should have Φ-Ψ angles that allow for both conformations. All the loops in the structure are considerably short, ranging from one to four residues (**Fig. 5C**), meaning that the flexibility of the loops largely relies on the Φ-Ψ torsion angle of residues. Glycine has been known as the least sterically hindered amino acid as compared to all others. Three Gly residues (G87, G153, G183) are found in different loops of gp12NTD, and they are all conserved in gp20NTD (**Fig. 5B & C**). Gp20NTD has an additional G137 in the α3α4 loop. Another amino acid that can introduce different turns in a peptide chain is proline. The *cis-trans* interconversion of X-Pro peptide groups could switch a sharp turn to a mild one, thus making the structure more extended. Strikingly, five Pro residues in gp12NTD and six in gp20NTD are found nowhere else but at the first helical position (position N1) of α3, α4, α6, α7, α8, and five of them are conserved between gp12NTD and gp20NTD (**Fig. 5B & C**). All of the X-Pro peptide groups are in the *cis* form in the structure, introducing a sharp turn between successive helices. Given that the *cis* and *trans* forms of X-Pro peptide groups are almost isoenergetic (40), and no favor is observed on one over the other (41), it is possible that, under certain circumstances, interconversion from *cis* to *trans* form occurs, promoting the extension of the molecule to a linear conformation. The extra Pro in gp20NTD is at the N1 of α2 where gp12NTD has an Arg89 instead. However, the G87 in this loop of gp12NTD as mentioned should be able to provide certain flexibility. No Pro is found between α4 and α5 in both gp12NTD and gp20NTD. These two helices are positioned in the structure with an obtuse angle of ∼120°, thus may already be extended enough. Taken together, the Gly in loop regions and Pro on N1 positions provide structural basis for extending the gp12NTD/gp20NTD molecule to a linear form.

Phage T7 has a structurally well-defined internal core, and its DNA-injection proteins may undergo a transient partial unfolding process followed by refolding on the host envelope. For other podoviruses, however, the DNA-injection proteins are probably partially unfolded while inside the capsid, thus might be ready to travel through the tail channel without additional conformational changes. But still, they refold once at the host cell envelope. The protein topology and the pattern of specifically deployed Gly and Pro discussed above enhances structural flexibility, favoring not only partial unfolding but also refolding.

The nsEM reconstruction of the full-length gp12 (31) revealed a tube-like architecture, suggesting gp12 as a component of the extended tail. The gp12 EM reconstruction is a decamer, while the X-ray structure of gp12NTD we determined here is an undecamer. In the EM study, class averages generated from reference-free 2D classification of gp12 full-length cryoEM images only showed dominantly 10-fold symmetry (31). *In vitro* assembled Sf6 gp12NTD clearly shows C11 symmetry (**Fig. S1A**, right panel). The symmetry of the gp20NTD in the nsEM 2D class average is not well resolved, but is likely C11 (**Fig. S1C**). The EM and X-ray structures differ in sequence at the two N-terminal transmembrane helices and the C-terminal domain (CTD). The N-terminus could potentially play a role in oligomerization since there are four G/AXXXG/A motifs found in this position that are known to promote membrane protein oligomerization (42). On the other hand, the CTD probably does not affect oligomerization since we find that gp12CTD exists as a monomer in solution. In fact, oligomerization polymorphism has been observed in many ectopically expressed and assembled phage portals such as the portals of P22(43), T7(44), T3(45), SPP1(46), and also HSV-1(47). A modified purification protocol for P22 portal including heat shock and ultracentrifugation was proved efficient in producing homogenous dodecamer which otherwise is a mixture of different oligomers (48). In our case, purification protocol is likely an important factor leading to the different oligomerization states of gp12 since the full-length protein, but not the NTD, was purified through denature-refolding process. We also notice some different properties between full-length protein and the NTD. One example is that the solubility of the NTD was found to be highly dependent on salt concentration, protein tending to precipitate at NaCl concentration below 200mM. Directly fitting the undecamer into the EM map resulted in a correlation of 0.9283 (**Fig. S6)**. Except for the symmetry mismatch, visual inspection found two loops (loops connecting α1α2 and α6α7), a small fragment of helix α3, and the N termini being outside of the map. There was extra map volume at the N termini, consistent with our N-terminal truncation. We consider that although the oligomerization state is different in the EM and X-ray structures, the tertiary structure should be considerably similar.

### A model for the on-site assembly of the DNA-injection apparatus

Based on these results, we propose a model for the assembly of the DNA-injection apparatus (**Fig. 6**). Prior to infection, the three DNA-injection proteins are loosely clustered around the portal barrel, likely at a partially unfolded state (**Fig. 6A**). After adsorption to the host bacterium, the tail plug is released, triggering the ejection of the DNA-injection proteins (**Fig. 6B-D**). Given that (i) the tail channel has space for only one helix, (ii) gp12NTD/gp20NTD has the structural properties for potential partial unfolding, and (iii) all the three proteins are predicted to have only helices, we propose that all the three proteins go through the tail channel as linear strings of α-helix one molecule at a time. Afterwards, the proteins refold in the host envelope dominated mostly by hydrophobic interactions and finally assemble into a DNA-conducting-channel. Although it is yet not known in which order the protein ejection happens, a sequential ejection model gp11-gp12-gp13 is proposed here based on some considerations. For example, in phage T7, gp14 (Sf6-gp11 counterpart in size) associates only with the outer membrane while gp15:gp16 complex associates with both membrane (12). In order for gp15:gp16 to access the inner membrane, gp14 may be first ejected and form a transmembrane ring on the outer membrane. Both, Sf6-gp12 and Sf6-gp13 have predicted transmembrane helices, but Sf6-gp13 counterpart (P22-gp16) was experimentally proved to partition into cytoplasmic membrane. Therefore, in the working model, gp11 is in the outer membrane and gp13 is in the inner membrane. What is more, we found that gp12 binds gp13 with the C-terminal 27 residues (**Fig. S7**), leading to the arrangement of the gp12 stem domain close to gp13. One intriguing thing is that such spatial arrangement of gp11, gp12, and gp13 matches the protein sequence conservation.

**Fig. 6.**
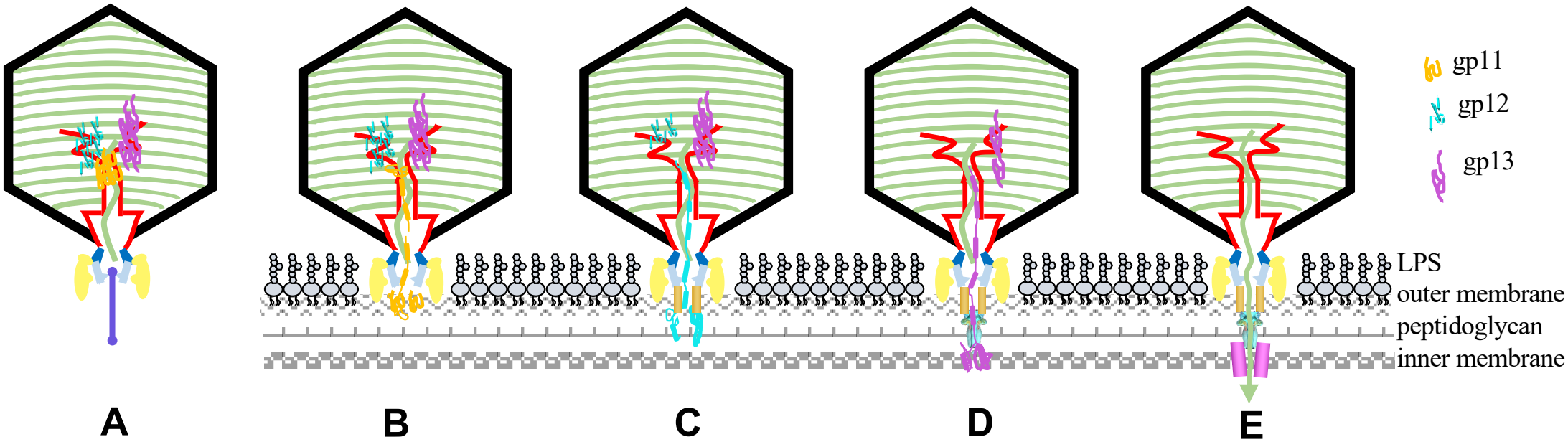
A working model of Sf6 DNA-injection apparatus assembly. (A) In a mature Sf6 phage, gp11, gp12, and gp13 are loosely bound to the barrel of the portal, where they are likely partially unfolded. (B-D) Once infection is triggered, the three proteins are translocated through the tail channel at a partially unfolded state as helical segments (indicated by bumps on strings), followed by protein refolding and assembly in cell envelope. The order of translocation and the detailed final structure in host membrane remains unclear. Gp12 tube is shown as the EM map (EMDB 6330). (E) The DNA-injection apparatus assembly is completed and serves as a channel for DNA injection.

Sequence alignment between Sf6 and P22 orthologues show that gp8 (the Sf6 protein that gp11 docks on), gp11 and the crown domain of gp12 are highly conserved while the stem domain of gp12 and gp13 are more diverse. Nevertheless, more further studies are required to appreciate the whole structure of the DNA-injection apparatus.

## MATERIALS AND METHODS

### Protein expression and purification

Three Sf6-gp12NTD constructs and their P22-gp20 orthologs were generated. They are Sf6-gp12(65-183)/P22-gp20(67-186), Sf6-gp12(65-211)/P22-gp20(67-214), and Sf6-gp12(65-221)/P22-gp20(67-224).

The DNA fragment encoding each construct was cloned into pET28b (Novagen) between *Nde1*/*Xho1* with an N-terminal 6xhis tag. Proteins were overexpressed in *E. coli* strain B834(DE3) with the induction of 1mM IPTG at 30°C for 3 hours. They were first purified by Ni affinity column and their homogeneity was analyzed by size exclusion chromatography (SEC) on Superdex 200. Sf6-gp12(65-183) and P22-gp20(67-186) showed a single peak corresponding to a monomer based on globular protein markers. Sf6-gp12(65-211/221) and P22-gp20(67-214/224) showed a large peak of oligomer and a much smaller peak of monomer, suggesting that these proteins spontaneously form a single species of oligomer in solution.

### Crystallization, X-ray data collection and crystallographic analysis

Sf6-gp12(65-211) was crystallized in 1.26M (NH_4_)_2_SO_4_, 0.1 M MES pH 6.0. P22-gp20(67-214) was crystallized in 10% PEG 8,000, 0.1 M Sodium Acetate Trihydrate pH 5.0, 0.1 M MgCl_2_, 0.4M NaCl. Selenium-labeled gp20(67-214) was crystallized in 3% PEG 8,000, 0.1 M Sodium Acetate Trihydrate pH 4.0, 0.1 M MgCl_2_. Data collection and processing was done at beamlines APS 23ID-D and SSRL 12-2.

The structure of gp20(67-214) was solved by Single-wavelength Anomalous Diffraction (SAD) via CCP4-CRANK2(49). The poly-Alanine model of gp20(67-214) structure was then used as a template to solve gp12(65-211) structure via Phenix Autosol(50, 51). Both structures were refined using Phenix and Coot(52).

### Negative staining EM

Protein sample (0.3 mg/ml for Sf6-gp12(65-211); 0.03mg/ml for P22-gp20(67-214); 9mg/ml for Sf6 DNA-injection apparatus) was applied onto an EM grid for one minute, after which the excess moisture was wicked off with a piece of filter paper and the grid was rinsed in a protein buffer drop and a 1% Uranyl Acetate drop and dried. Lastly, the grid was soaked in a drop of 1% Uranyl Acetate for one minute before it was blotted dry. The samples were examined under the FEI Field Emission Transmission Electron Microscope (TEM) operating at 200kV.

### In vivo assembly and isolation of phage Sf6 DNA-injection apparatus

M94 cells were cultured to OD_600_=0.6 and pelleted. Cells were resuspended in 37°C PBS buffer containing 1mM MgCl_2_. Purified Sf6 (protocol from (53)) was added with a MOI of 500. The culture was incubated at 100rpm 37°C for 15min, then cells were pelleted and resuspended in lysis buffer (20mM Tris-HCl pH 7.4, 150mM NaCl). The cells were treated with 0.2mg/ml lysozyme and 2mM EDTA (pH8). Spheroplasts were achieved by 45min incubation on ice and 15min in 37°C water bath, followed by lysis with 1mM PMSF and 1% LDAO (43.6mM). As the lysis near completion, 4mM MgCl_2_ was added to active DNase for degradation of DNA. Additional 4mg DNaseI was gradually added to assist DNA degradation. Within 10min after addition of DNaseI, 10mM EDTA (pH8) was added to prevent re-aggregation of cell membrane and walls. Cell debris was removed. Phage particles were then collected by high-speed centrifugation at 26,892g, 4°C for 4 hours. The pellet was resuspended in lysis buffer containing 1mM MgCl_2_ and 1.4mM LDAO (10CMC) for overnight. Insoluble residue was removed by simple centrifugation and the prep was then examined with negative staining EM for phage particles associated with the DNA-injection apparatus.

## ACKNOWLEDGMENTS

We thank the staff at the Stanford Synchrotron Radiation Lightsource (SSRL) and the Advanced Photon Source GM/CA-CAT for beamline access for X-ray data collection. Molecular graphics and analyses were performed with the UCSF Chimera package. This work was supported by the grants P20 GM103418 and P30 GM103326 from the National Institute of General Medical Sciences of the National Institutes of Health.

---

**Table S1.** Contact residues between gp12NTD monomers observed in the crystal structure.

|  | ID | Atom 1 |  |  | Atom2 |  |  | Distance |
|---|---|---|---|---|---|---|---|---|
| Hydrogen bonds | 1 | G | 78(GLN) | NE2 | H | 97(THR) | O | 3.386Å |
|  | 2 | G | 120(SER) | OG | H | 89(ARG) | NH2 | 2.704Å |
|  | 3 | G | 123(THR) | OG1 | H | 114(ASP) | OD1 | 2.942Å |
|  | 4 | G | 129(ARG) | NH1 | H | 179(MET) | O | 3.327Å |
|  | 5 | G | 129(ARG) | NH1 | H | 182(LEU) | O | 3.347Å |
|  | 6 | G | 193(LYS) | NZ | H | 189(ASN) | OD1 | 3.084Å |
|  | 7 | G | 197(ARG) | NH1 | H | 192(ASP) | O | 2.386Å |
| Salt bridges | 1 | G | 116(ASP) | OD1 | H | 89(ARG) | NH1 | 2.994Å |
|  | 2 | G | 116(ASP) | OD2 | H | 93(ARG) | NH1 | 2.550Å |
|  | 3 | G | 148(GLU) | OE1 | H | 93(ARG) | NH2 | 2.904Å |
|  | 4 | G | 148(GLU) | OE2 | H | 93(ARG) | NH2 | 2.566Å |
|  | 5 | G | 148(GLU) | OE1 | H | 89(ARG) | NH2 | 3.969Å |
|  | 6 | G | 116(ASP) | OD1 | H | 93(ARG) | NH1 | 2.933Å |
|  | 7 | G | 197(ARG) | NE | H | 192(ASP) | OD1 | 3.792Å |
|  | 8 | G | 197(ARG) | NH1 | H | 192(ASP) | OD1 | 3.260Å |
|  | 9 | G | 197(ARG) | NH2 | H | 192(ASP) | OD1 | 4.031Å |
|  | 10 | G | 197(ARG) | NH2 | H | 192(ASP) | OD2 | 3.393Å |
|  | 11 | G | 197(ARG) | NH1 | H | 192(ASP) | OD2 | 3.279Å |
| Hydrophobic interactions | 1 | G | LEU130 |  | H | ILE121, LEU177, VAL152, VAL154 |  |  |
|  | 2 | G | LEU182, VAL190 |  | H | ILE185, PHE188 |  |  |

**Fig. S1.**
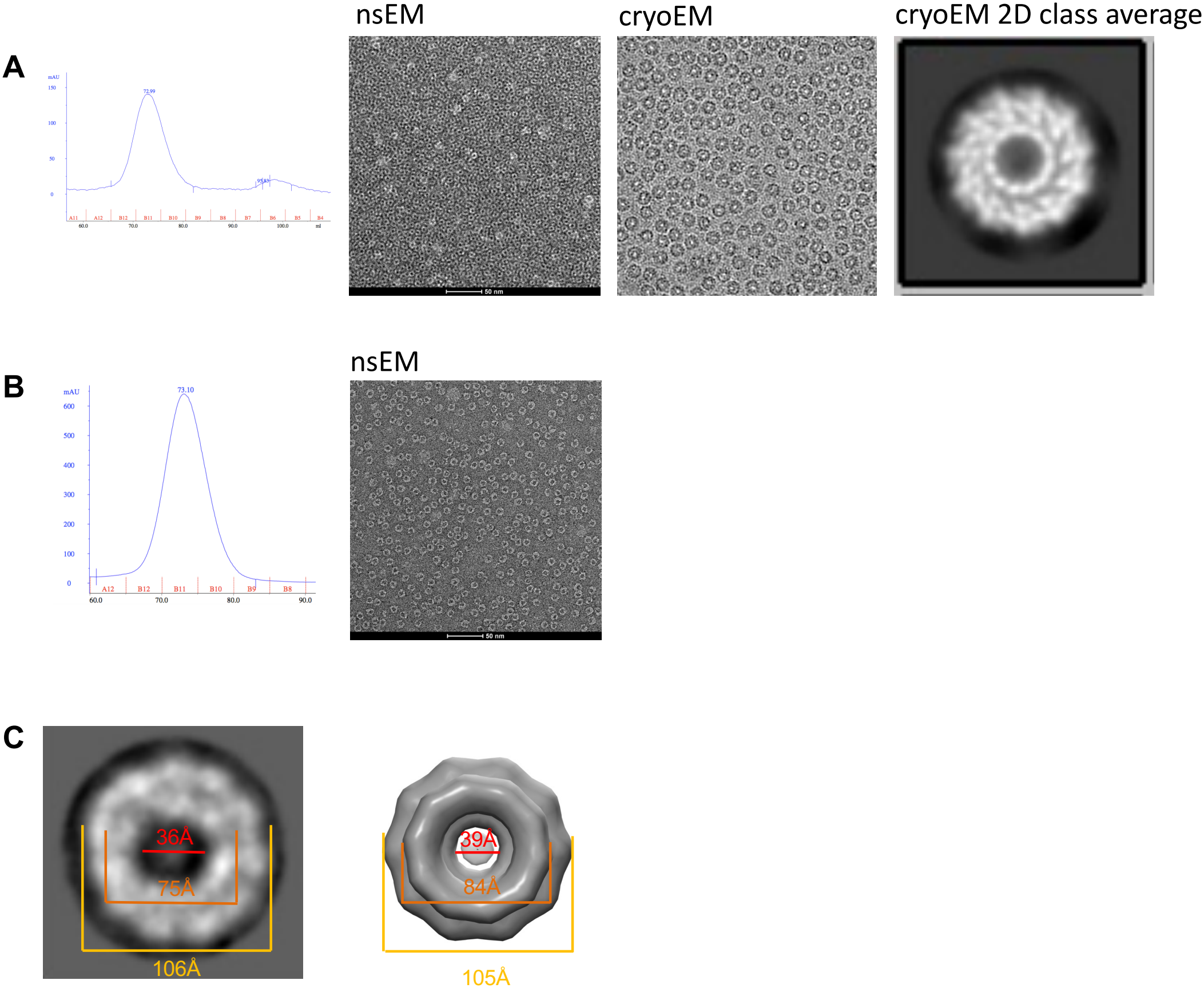
Gp12NTD forms a ring assembly resembles the crown domain of the full-length EM reconstruction. (A) Size exclusion chromatograph shows that most gp12NTD molecules exist as an oligomer in solution. The nsEM and cryoEM micrographs reveal that it forms a ring structure. The right panel shows a representative 2D class average showing the C11 symmetry. (B) Gp20NTD also exists as an oligomer in solution. The nsEM reveals that it forms a ring structure. (C) The dimensions of gp20NTD (left, a representative 2D class averaging from nsEM images) suggest that the NTD may correspond to the crown domain. On the right is the view of the crown domain of gp12 docamer along the 10-fold axis (EMDB 6330).

**Fig. S2.**
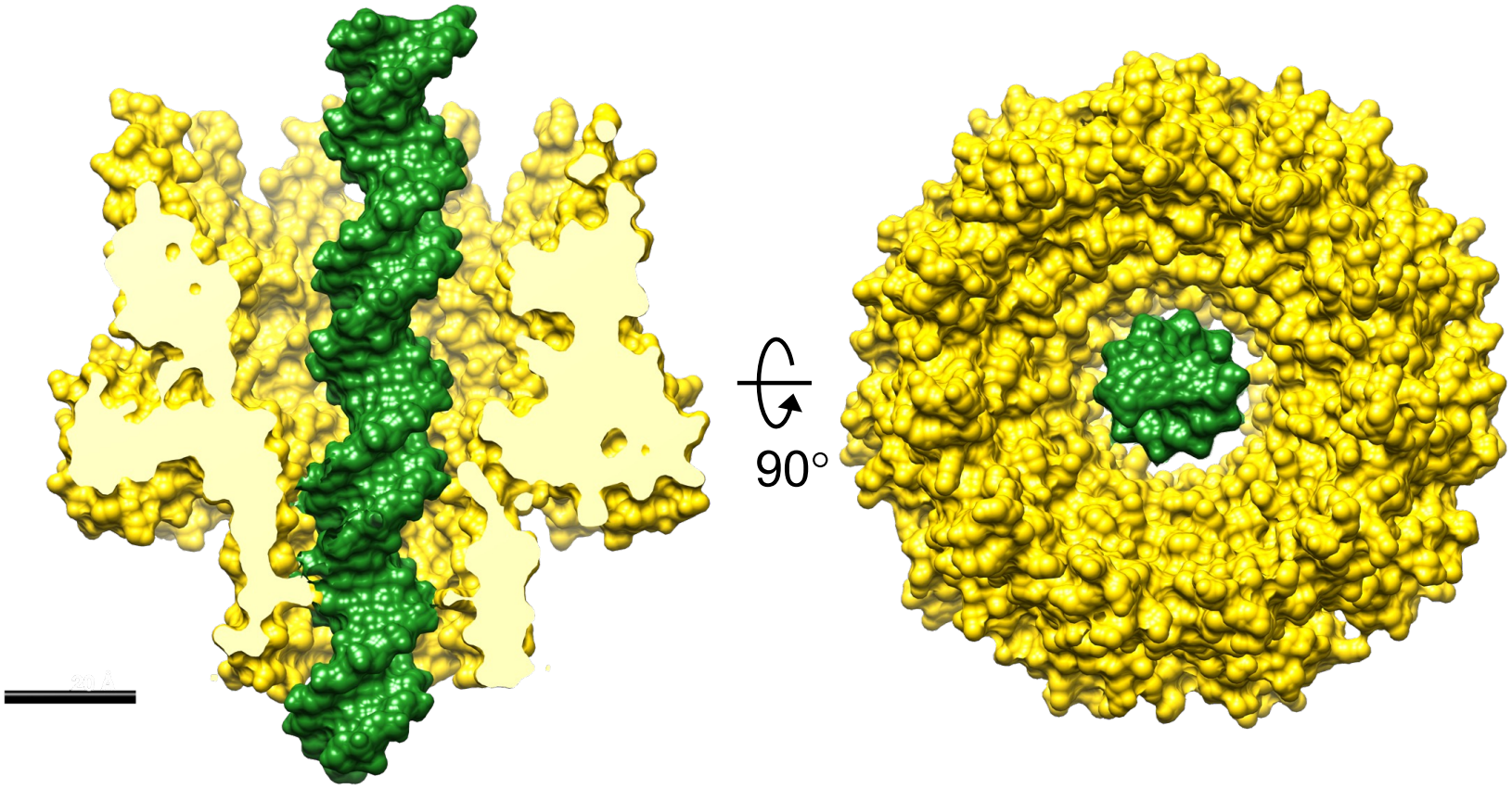
Fitting of dsDNA into the channel of the gp12 undecameric assembly. A standard B-form dsDNA molecule (green molecular surface) is manually fitted in the gp12 undecamer (gold molecular surface). Bar, 20 Å.

**Fig. S3.**
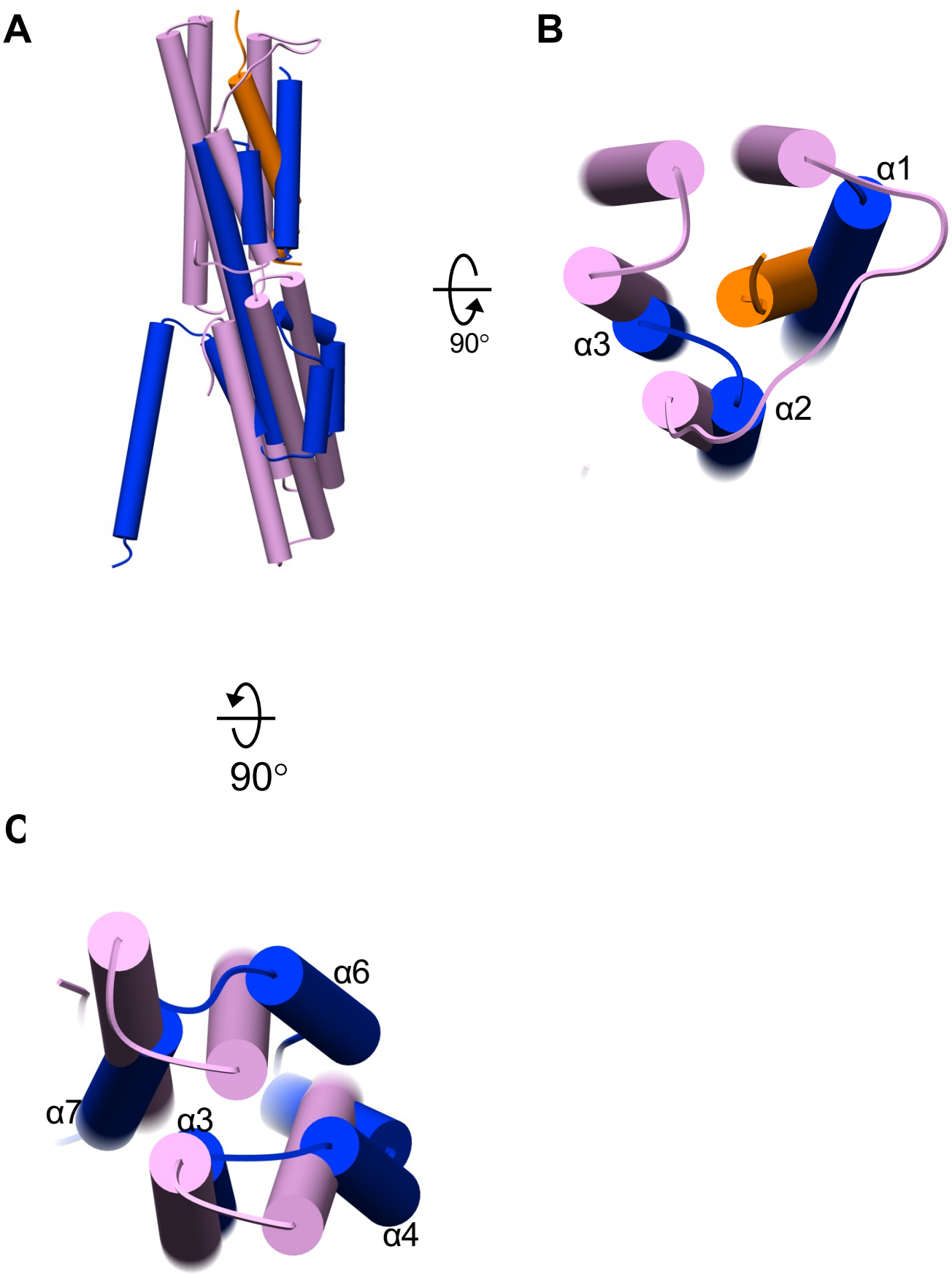
3D superimposition of gp12NTD and the HMP-1:HMP-2 complex. Gp12NTD is colored blue and labeled with helix names; HMP-1 is colored purple and HMP-2 is colored orange. Side, top (gp12NTD three-helix bundle), and bottom (gp12NTD four-helix bundle) views are shown in (A), (B), and (C) respectively. The labeled helices adopts similar spatial arrangement but with crossing angles.

**Fig. S4.**
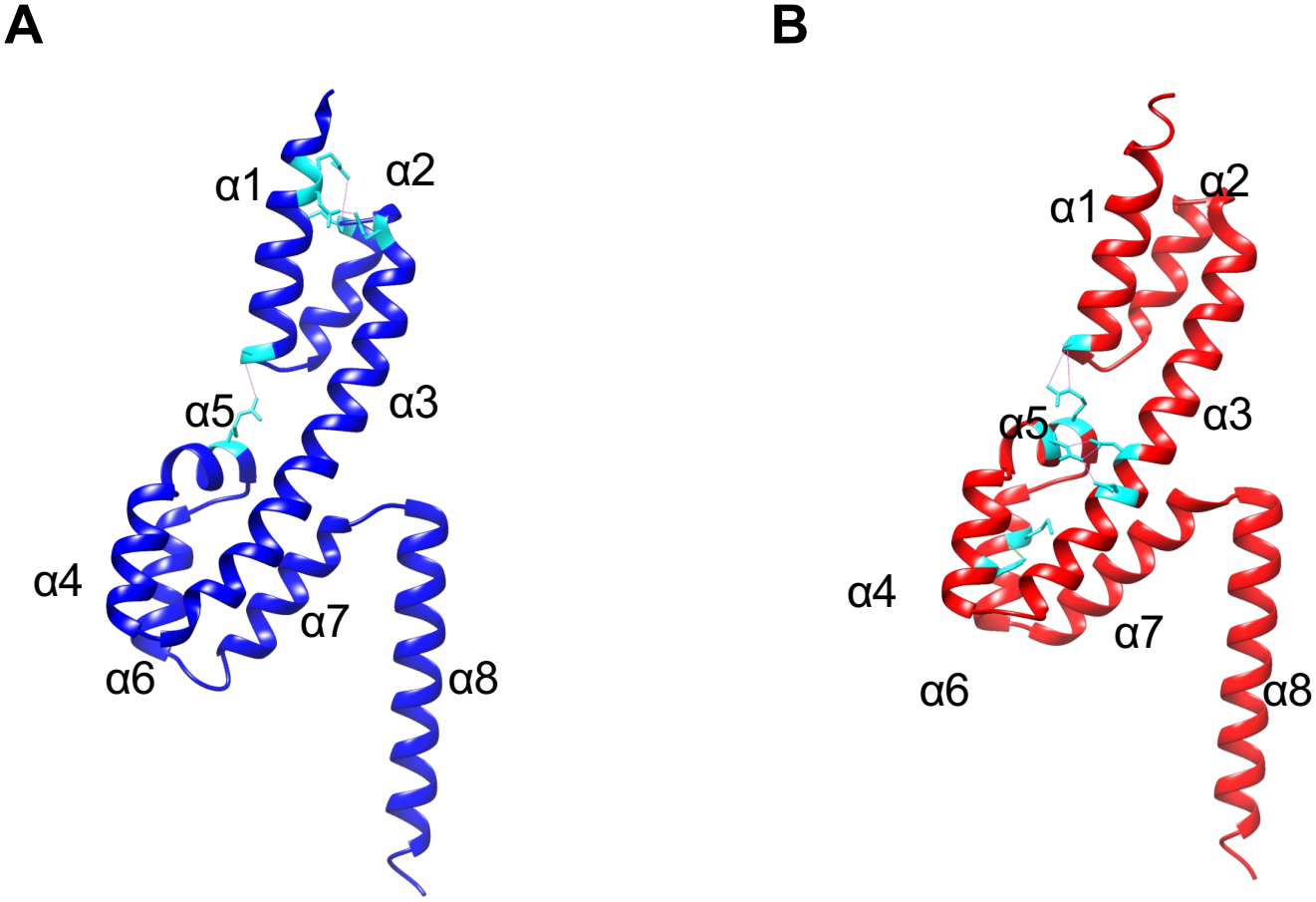
Inter-helical hydrogen bonds. (A) Gp12NTD is colored blue and (B) gp20NTD is colored red. Residues forming inter-helical H bonds are shown with sidechain and colored cyan. H bonds are shown as magenta lines.

**Fig. S5.**
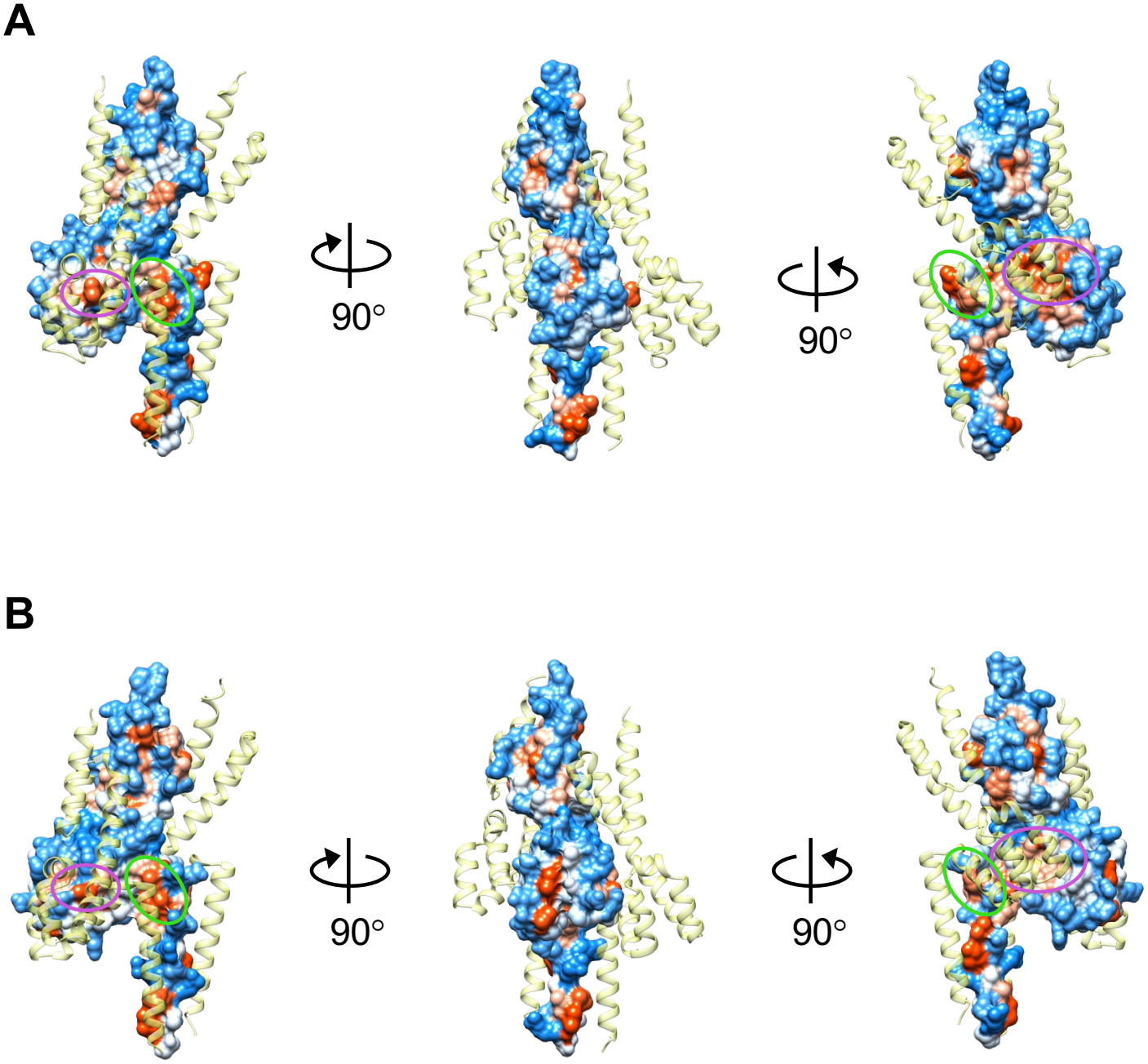
Intermolecular hydrophobic interactions in gp12NTD (A) and gp20NTD (B). Three neighboring monomers are shown with the middle one represented as molecular surface colored according to hydrophobicity and the two on side as transparent ribbons colored in yellow. The top two hydrophobic interactions in each structure are highlighted with ovals in corresponding colors in the side views. The hydrophobicity is calculated with UCSF Chimera, from dodger blue for the most hydrophilic, to white, to orange red for the most hydrophobic.

**Fig. S6.**
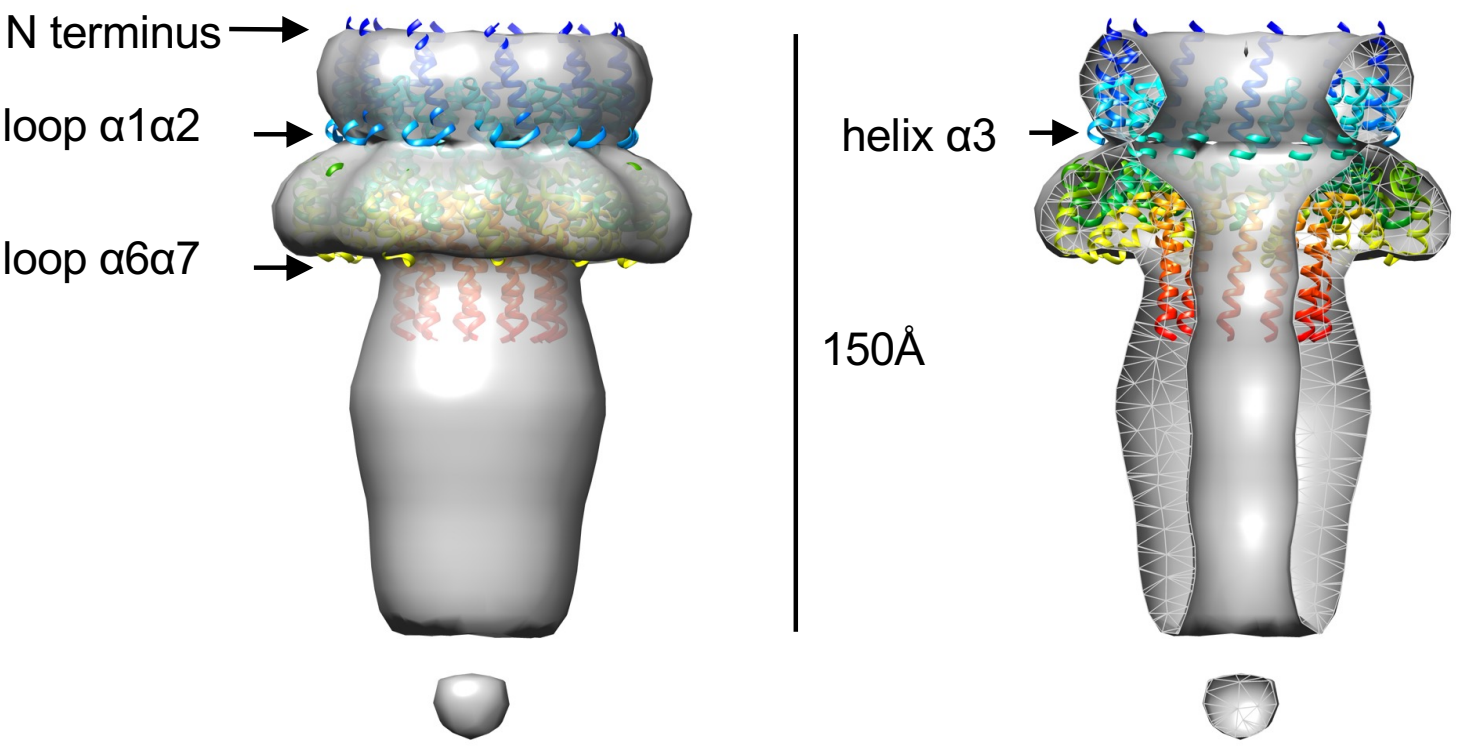
Undecameric gp12NTD fitted in the decameric gp12 EM map. The regions that do not fit with the map is indicated by arrows, including loop α1α2, loop α6α7, helix α3, and the N terminus. Map: EMDB 6330.

**Fig. S7.**
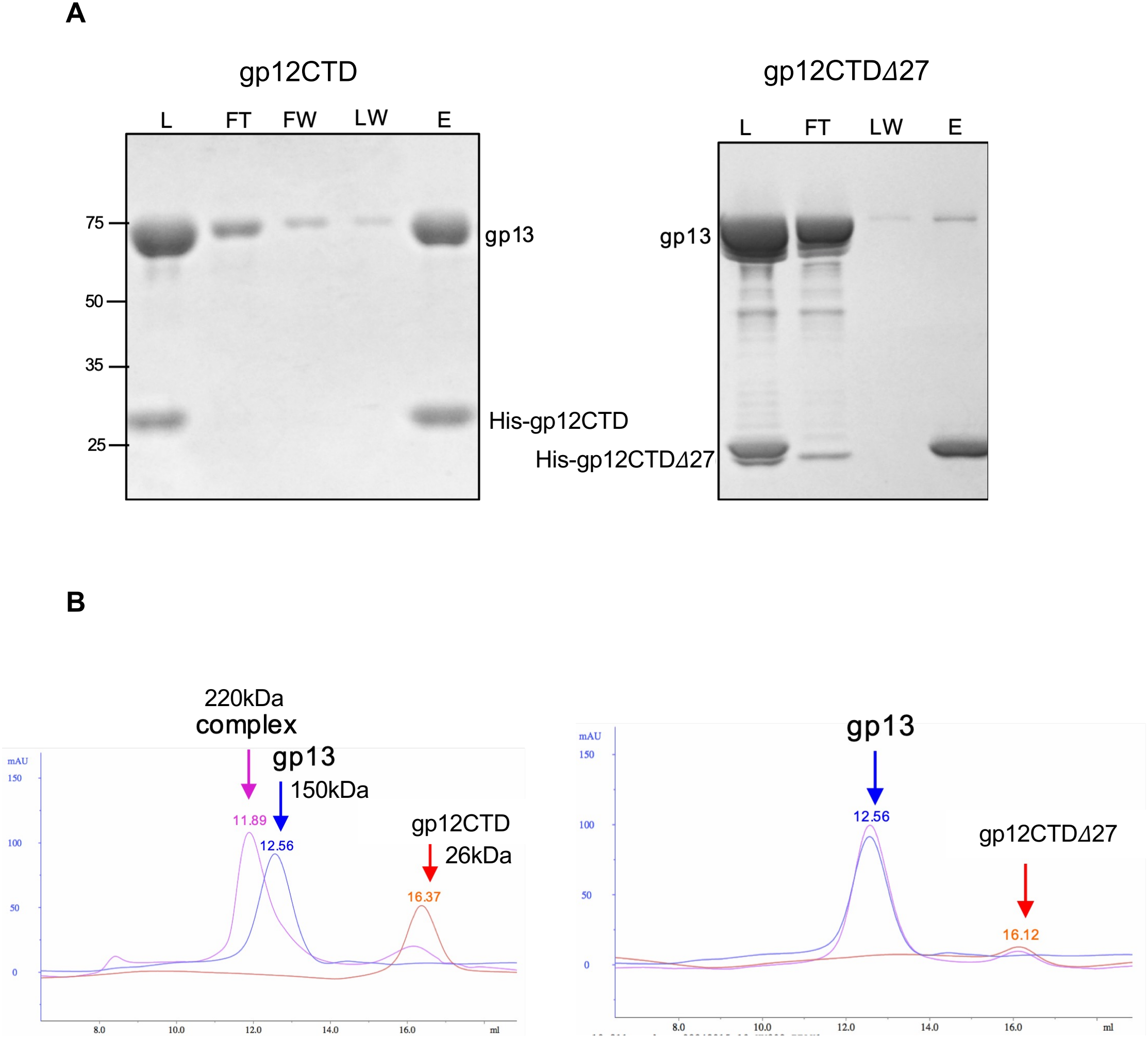
The gp12 C-terminal 27 residues are essential for interacting with gp13. (A) SDS-PAGE of the pull-down assay. The his-tagged gp12CTD (residues 211-431) and gp12CTDΔ27 (residues 211-404) are used to pull down tag-free gp13 in solution. The protein gel shows that his-gp12CTD, but not his-gp12CTDΔ27, yields significant amount of gp13. L: loading mixture; FT: flow-through of nickel beads; FW: first wash of nickel beads; LW: last wash of nickel beads; E: elution. (B) Size exclusion chromatograms of gp12CTD and gp13 co-purification. On the left, gp12CTD and gp13 are loaded on the size exclusion column separately and their own peaks are generated before the gp12CTD-gp13 protein mixture is loaded on the same column. The emergence of the high-molecular-weight peak suggests the formation of gp12CTD-gp13 complex. However, on the right, gp12CTDΔ27 dose not form such a peak with gp13.

## Notes

### Competing Interest Statement

The authors have declared no competing interest.

### Summary of Updates

1. Minor editing on the title and Abstract to make them more concise. 2. The "Introduction" section was edited for conciseness. 3. The last section in "Results and Discussion" was split into two sections: "Structural features that enable DNA-injection proteins to pass through the narrow tail tube" and "A model for the on-site assembly of the DNA-injection apparatus".

